# Mapping the circular RNA interactome reveals host factors that set IRES-dependent protein output

**DOI:** 10.64898/2026.12.17.775052

**Authors:** Kuo-Chieh Liao, Tzuen Yih Saw, Ashley Jong Ghut Aw, Teodorus Theo Susanto, Tong Zhang, Wen Ting Tan, Damian Guan Ghee Ang, Kia Ngee Low, Yee Jiun Kok, Xuezhi Bi, Yue Wan

## Abstract

Circular RNAs (circRNAs) translated from internal ribosome entry sites (IRESes) are an emerging therapeutic modality, yet how host proteins regulate their translation is unclear. We clustered >6,000 picornaviruses 5′ UTRs and measured ribosome load for 74 natural and consensus Type I IRESes in circRNAs by polysome profiling in HEK293T and RD cells, identifying natural and synthetic IRESes that outperform the widely used CVB3 IRES by up to 2.4-fold. Aptamer-based capture of circRNAs followed by mass spectrometry revealed hundreds of shared, cell-type-specific and IRES-specific binding proteins enriched for translation factors, and identified trans factors whose binding are positively and inversely correlated with IRES strength. Knockdown experiments identified the RNA helicase DHX30 as a positive regulator and the kinase NEK7 as a negative regulator of circRNA protein output. DHX30 binds multiple IRES domains, increases protein output on most Type I, II and V IRES-circRNAs, and acts through its RNA-binding domain alone. Combining an optimized IRES with DHX30-RBD delivery and NEK7 depletion increased circRNA protein output up to 4.4-fold across different payloads, expanding the tool box of RNA binding proteins that can tune circRNA protein production.

## Introduction

Circular RNA (circRNA) has emerged as a platform for mRNA therapeutics (Chien et al., 2026; Liu and Chen, 2022; Niu et al., 2023; O’Leary et al., 2025; Ugwu et al., 2026). Its covalently closed structure lacks the free ends targeted by exonucleases, so circRNAs persist longer in cells and support more durable protein production than linear mRNA (O’Leary et al., 2025). Several methods now generate circRNA efficiently in vitro, most commonly ribozyme-based strategies such as the Group I permuted intron–exon (PIE) system (Chen and Lu, 2021; Liao et al., 2025; Puttaraju and Been, 1992; Shen et al., 2025; Wesselhoeft et al., 2018). Engineered circRNAs have shown promise as vaccines against viruses, including SARS-CoV-2 (Qu et al., 2022; Swingle et al., 2025) and Zika (Liu et al., 2024), as cancer immunotherapies (Amaya et al., 2023; Hu et al., 2025; Yu et al., 2025), in autoimmune and metabolic disease models (Wang et al., 2026), and as vehicles for genome and cell engineering (Tong et al., 2025).

Because circRNAs lack a 5′ cap, they must recruit ribosomes through cap-independent mechanisms (Margvelani et al., 2025). The most widely used of these is the internal ribosome entry site (IRES), a structured RNA element that recruits the translation machinery directly (Martinez-Salas et al., 2017). IRESes originate from many animal viruses, and cellular IRESes also have important biological roles (Abdullah et al., 2023). Although short motifs can drive circRNA translation (Fan et al., 2022), most therapeutic circRNAs use viral IRESes, which support higher protein output (Wesselhoeft et al., 2018), and their activity can be increased further by optimizing IRES sequences or by recruiting RNA-binding proteins that enhance translation (Chen et al., 2021; Chen et al., 2023; Lu et al., 2026; Yu et al., 2026).

Viral IRESes are classified into types by their structure and by the host factors they need to recruit ribosomes (Mailliot and Martin, 2018; Martinez-Salas et al., 2017). Type I, II and V IRESes have drawn particular attention because they drive robust protein production in circRNAs (Huang et al., 2026; Sychla et al., 2026). Their activity depends on IRES trans-acting factors (ITAFs), host RNA-binding proteins that remodel IRES structure or bridge it to the ribosome (Lee et al., 2017). ITAF levels vary between cell types, and this variation can determine how well a given IRES performs in a given tissue (Guest et al., 2004; Merrill et al., 2006). Cell-type-specific ITAFs therefore offer a route to tissue-restricted circRNA expression (Feng et al., 2024).

Once delivered into cells, circRNAs encounter many host proteins, and these interactions shape their fate (Chen et al., 2017; Mo et al., 2026). IRES-containing circRNAs are likely to engage ITAFs in addition to general RNA-binding proteins, but which factors bind, and which of them limit or promote translation, has not been defined systematically. Nor is it known how these factors differ between IRESes or between cell types.

Here, we combined IRES discovery with interactome mapping to address these questions. We clustered >6,000 picornaviruses 5′ UTRs and measured the ribosome load of 74 natural and consensus Type I IRESes in circRNAs by polysome profiling in HEK293T and muscle-derived RD cells. We then used an S1 streptavidin aptamer built into the circRNA splice junction to capture circRNA-associated proteins for mass spectrometry. This approach revealed cell-type-dependent and IRES-specific binding proteins. Among them, the RNA helicase DHX30 promotes and the kinase NEK7 restrains circRNA translation. DHX30 raises ribosome load on circRNAs through its RNA-binding domain, and combining an optimized IRES with DHX30-RBD delivery and NEK7 depletion increases circRNA protein output up to 4.4-fold. These findings identify host factors that regulate circRNA translation and suggest ways to further optimize circRNA therapeutics.

## Results

### Phylogeny-guided discovery of Type I IRESes that outperform CVB3 in circRNA

The coxsackievirus B3 (CVB3) IRES is among the most widely used elements for circRNA translation (Chen et al., 2023; Wesselhoeft et al., 2018; Wesselhoeft et al., 2019). To ask whether natural sequence diversity contains stronger Type I IRESes, we aligned the 5′ UTRs of 6,337 picornaviruses and grouped them into 28 phylogenetic clusters (**Figure 1A**). The alignment preserved the six-domain architecture of Type I IRESes, with the greatest length and sequence variation in domains II–III and VI (**Figures S1A**). We selected two representative IRESes from each cluster. For the 16 clusters containing more than 50 sequences, we also derived 16 synthetic consensus IRES from positions with >75% occupancy (IRESes #54-72) (**Figure S1B**)(Methods). Together with reference CVB3 strains, this gave a library of 74 IRESes, each placed upstream of a Citrin-HiBiT cargo in a PIE circRNA (**Figure S1C**).

**Figure 1.**
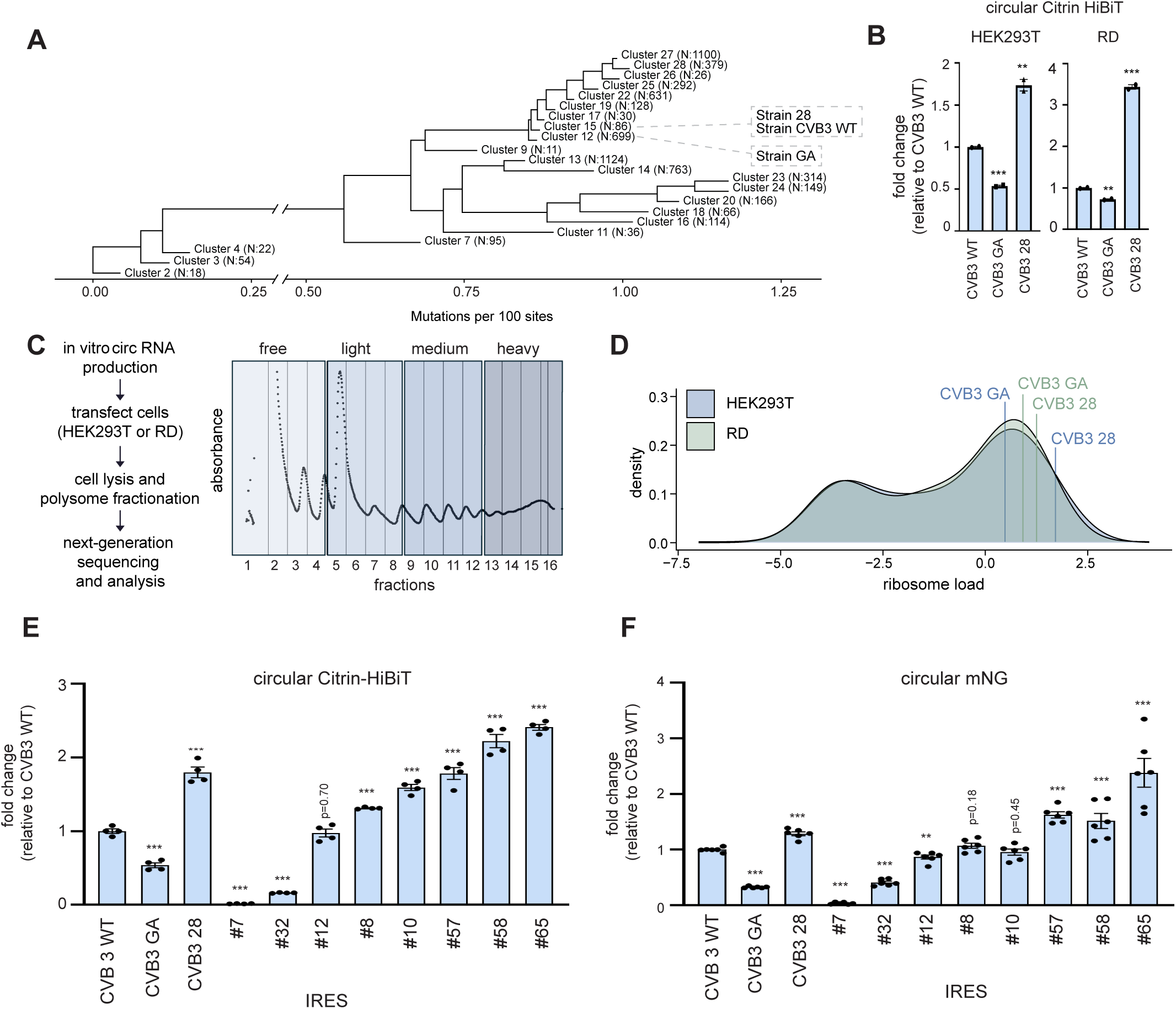
IRES discovery and circRNA interactome mapping. (A) Clustering of 6,337 sequences of Type I IRES, grouped into 28 clusters (N, sequences per cluster). Clusters containing CVB3 28, CVB3 WT and CVB3 GA are indicated. (B) Protein output of circular Citrin-HiBiT RNA carrying the indicated CVB3 IRESes in HEK293T and RD cells, relative to CVB3 WT. (C) Workflow for polysome profiling of the circRNA IRES library. Representative absorbance profile showing free, light, medium and heavy fractions. (D) Distribution of ribosome load across the IRES library in HEK293T and RD cells. (E) Output of circular Citrin-HiBiT carrying the indicated IRESes in HEK293T cells, relative to CVB3 WT. As in (F), with an mNG cargo. Statistical significance was determined using student’s t test: **, p<0.01; *** p<0.001. Each dot represents one biological replicate. Data are presented as mean ± SEM.

The library included two CVB3 variants from distinct clusters: the avirulent strain GA and strain 28 (Figure 1A)(Phillips and Tapprich, 2023). In HEK293T cells, circRNAs carrying CVB3 GA and CVB3 28 produced 0.54- and 1.73-fold the protein of CVB3 WT, respectively; in RD rhabdomyosarcoma cells the corresponding values were 0.75 and 3.4 (**Figure 1B**). These differences between closely related strains suggested that IRES sequence variation strongly affects circRNA output.

To measure translation across the full library, we electroporated the pooled circRNAs into HEK293T and RD cells and performed polysome profiling 6 hours later, sequencing the free, light, medium and heavy fractions (**Figure 1C**). We calculated a ribosome load score (ratio of heavy versus free) for each IRES. Ribosome load spanned a broad, bimodal range that was similar in both cell types (**Figure 1D**). CVB3 28 ranked above CVB3 GA in both lines, consistent with the reporter assay (**Figures 1B, D**).

We validated eight library IRESes spanning low, medium and high ribosome load in HEK293T cells 3 days after transfection. Protein output from Citrin-HiBiT circRNAs ranged from 0.02-fold (IRES #7) to 2.41-fold (IRES #65) relative to CVB3 WT (**Figure 1E**), and correlated with ribosome load (*R* = 0.7; **Figure S2**). The ranking was largely preserved with an mNeonGreen (mNG) cargo, where IRES #65 again gave the highest output (2.38-fold; **Figure 1F**). Thus, phylogeny-guided mining identified IRESes, including synthetic consensus IRESes #57, #58, and #65, that consistently outperform CVB3 WT and CVB3 GA across cargos.

### Aptamer capture maps cell-type- and IRES-specific circRNA binding proteins

To identify proteins that could explain these differences, we developed an affinity capture strategy for circRNA. We split an S1 streptavidin aptamer across the E1 and E2 exon fragments of the PIE construct, so that the aptamer forms only after circularization (**Figure 2A**). Circular CVB3 WT mNG RNA carrying the S1 motif bound streptavidin beads efficiently, whereas circRNA lacking the motif did not (**Figure S3A**). We incubated bead-bound circRNAs with HEK293T or RD lysate, eluted associated proteins and identified them by mass spectrometry, using motif-less circRNA as the negative control (**Figure 2A, Figure S3B**). Protein abundances were reproducible between replicates (*R*² = 0.92 in HEK293T and 0.91 in RD; **Figure S3C**).

**Figure 2.**
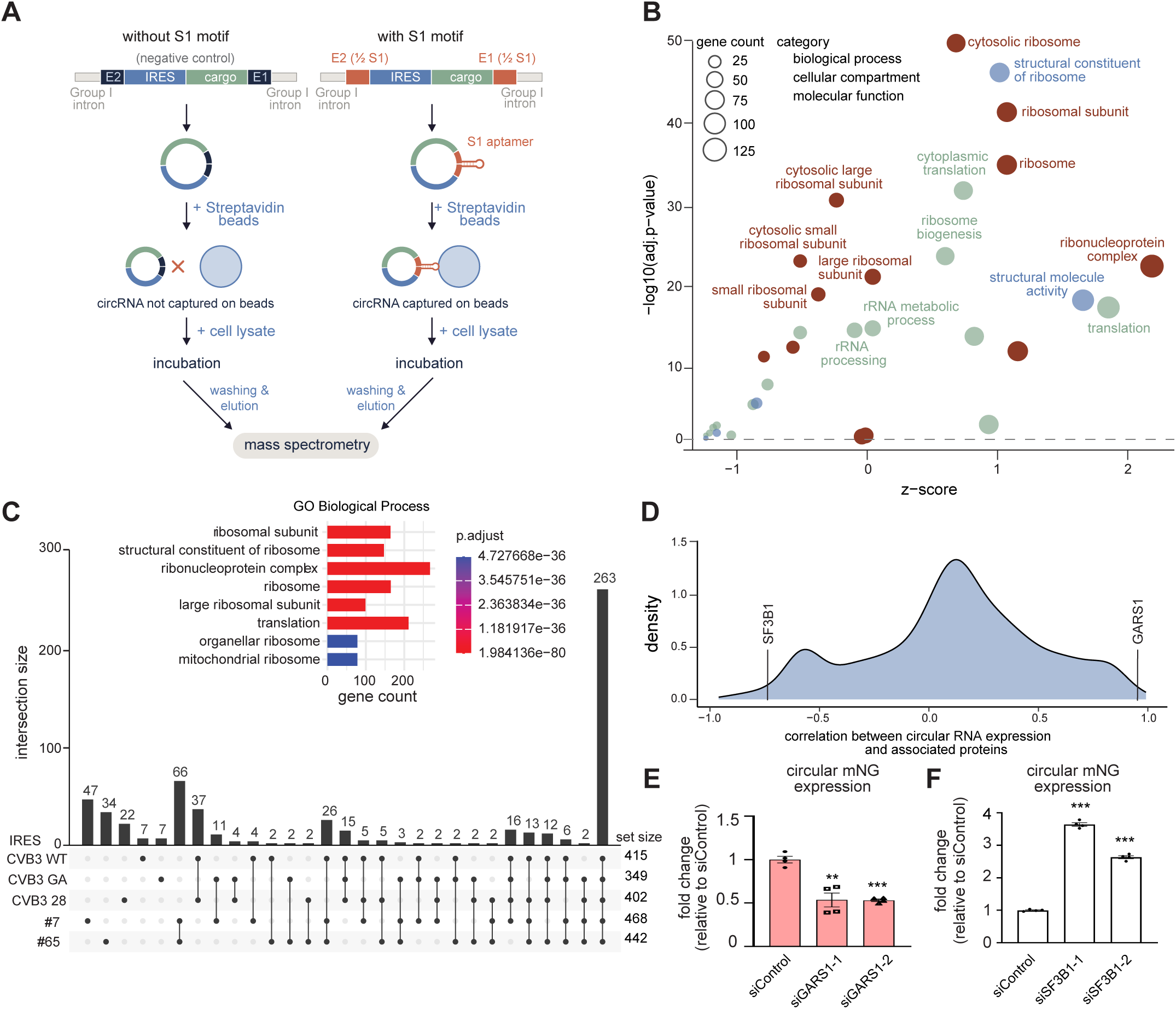
Mapping circRNA interactome. (A) S1-aptamer capture strategy. Halves of the S1 aptamer are placed in the E1 and E2 exon fragments so that the aptamer forms on circularization. circRNA without the motif serves as the negative control. (B) Gene Ontology (GO) enrichment of circRNA-associated proteins. The z-score indicates whether proteins in a GO term are mostly enriched (positive) or depleted (negative). (C) UpSet plot of proteins captured by mNG circRNAs carrying CVB3 WT, CVB3 GA, CVB3 28, IRES #7 or IRES #65. Inset, GO Biological Process enrichment of all protein binders identified by all five. (D) Distribution of correlations between circRNA protein output and binding enrichment of each associated protein. Selected proteins are labeled. (E)(F) Circular CVB3 WT mNG output after GARS1, and SF3B1 knockdown, relative to siControl, respectively. Statistical significance was determined using student’s t test: **, p<0.01; *** p<0.001. Each dot represents one biological replicate. Data are presented as mean ± SEM.

We identified 334 circRNA-associated proteins in HEK293T lysate and 258 in RD lysate. Of these, 131 were shared, 203 were specific to HEK293T and 127 to RD (**Figure S3D**). Cell-type-specific binding did not simply mirror mRNA abundance, as many cell-type-specific binders were expressed in both lines (**Figure S3D**). Gene Ontology analysis of all binders showed strong enrichment for cytosolic ribosome, ribosomal subunit, ribonucleoprotein complex and translation terms (**Figure 2B**). Known Type I IRES trans-acting factors, including PCBP2 and GARS1, were recovered, as were proteins involved in post-transcriptional regulation, innate immune sensing, growth signaling and transport. Most binders (63.5%) were broadly expressed across human tissues, and 36.5% showed tissue-enriched expression (**Figure S3F**).

Comparing our results to previous circRNA interactome studies showed only limited overlap (**Figure S3E**) (Chen et al., 2017; Mo et al., 2026). Out of all of our binders, IGF2BP1, IGF2BP3 and RPS3 were common to our datasets and Chen et al., and LRRK1 and NOP16 to our datasets and Mo et al. This low overlap likely reflects differences in capture chemistry, circRNA design and cell type, and suggests that the circRNA interactome is context dependent.

We next asked whether IRES identity shapes the interactome. We performed S1 capture in HEK293T lysate with mNG circRNAs carrying CVB3 WT, CVB3 GA, CVB3 28, the weak IRES #7 or the strong IRES #65 (**Figures S4A, B**). Replicates were highly correlated (*R*² = 0.85–0.98; **Figure S4C**). Most proteins (263) bound all five circRNAs and were enriched for ribosomal and translation terms (**Figure 2C**). Each IRES also recruited a distinct set of proteins, with the weak IRES #7 binding the largest unique set (47 proteins; **Figure 2C**).

To link binding to function, we correlated each protein’s enrichment with the translational output of the corresponding circRNA (**Supp. Table 1**). We observed a positive enrichment of GARS1 with output, which has been previously reported, as well as a surprising negative correlation of SF3B1 with output, which has not been reported before (**Figure 2D**). GARS1 promotes initiation on Type I poliovirus IRESes (Andreev et al., 2012), and its knockdown reduced circular CVB3 WT mNG output by ∼45% (**Figures 2E and S5A**). In contrast, knock down of SF3B1 increased CVB3 WT mNG output by ∼3 fold (**Figures 2F and S5A**), suggesting that that it is a repressor of circRNA protein expression. These data support the idea that the interactome contains functional regulators of circRNA translation, and that further functional characterization is needed to understand how SF3B1 represses circular RNA protein levels.

### DHX30 promotes and NEK7 restrains circRNA protein output

To test whether additional interactors regulate circRNA expression, we knocked down candidates detected in pulldowns from both cell lines (DHX30, EIF2S1), from only RD cells (NEK7, BRIX1), or from only HEK293T cells (GTPBP4) (**Figures S3D and S5A**). We then measured output from circular CVB3 WT mNG in HEK293T and RD cells (**Figure 3A**). Depletion of the translation initiation factor EIF2S1 reduced output to ∼0.4-fold in both lines, as expected (**Figure 3A**). DHX30 knockdown reduced output to 0.81-fold in HEK293T and 0.59-fold in RD cells (**Figure 3A**). GTPBP4 knockdown reduced output only in RD cells (0.52-fold), and BRIX1 knockdown had no effect (**Figure 3A**). By contrast, NEK7 knockdown increased output to 1.70-fold in HEK293T and 1.35-fold in RD cells (**Figure 3A**). Thus, four of five tested binders altered circRNA output in at least one cell line.

**Figure 3.**
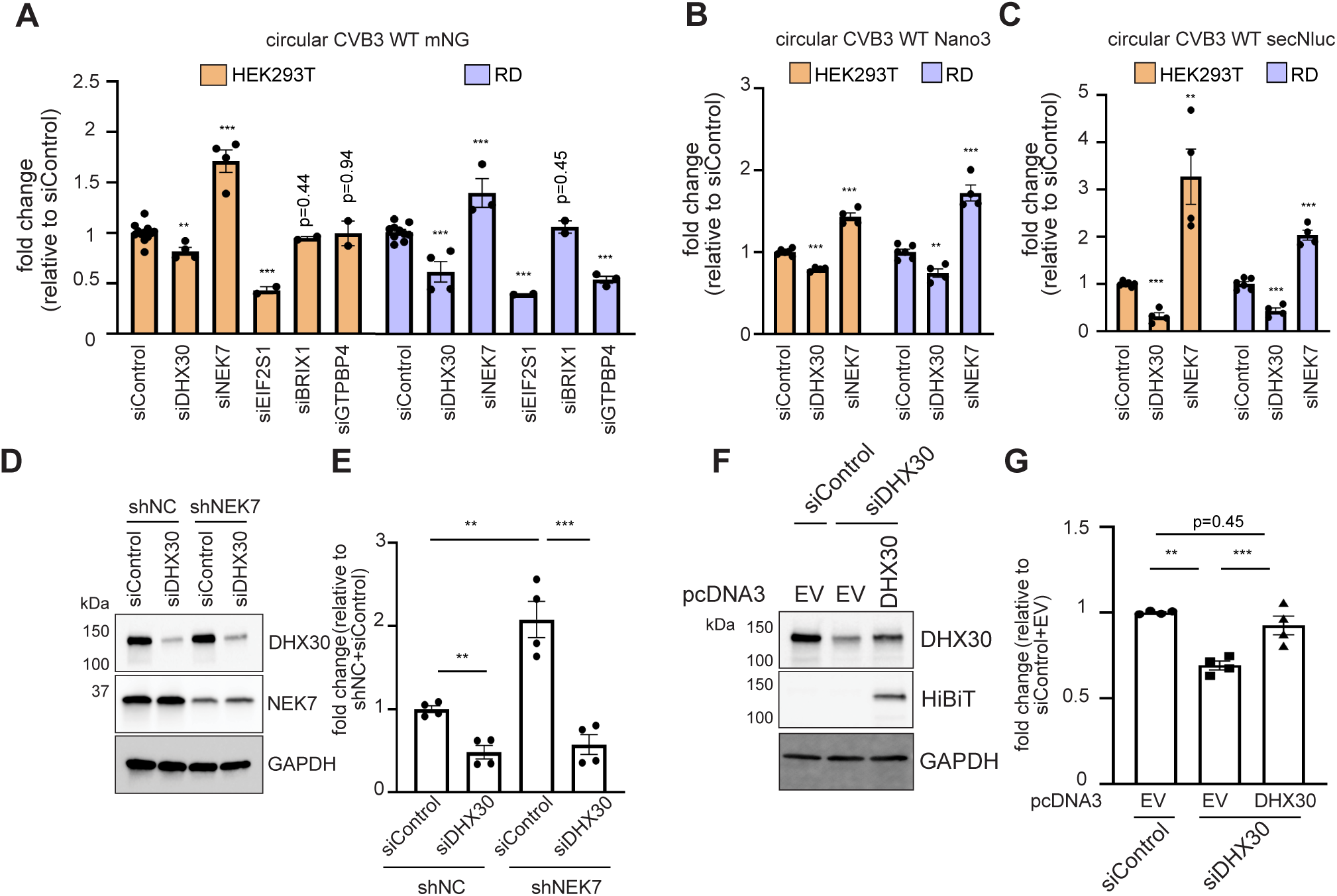
DHX30 and NEK7 regulate circRNA protein output. (A–C) Output of circular CVB3 WT mNG (A), Nano3 (B) and secNluc (C) after knockdown of the indicated factors in HEK293T and RD cells, relative to siControl. (D) Immunoblot of DHX30 and NEK7 in shNC and shNEK7 RD cells transfected with siControl or siDHX30. (E) Circular CVB3 WT mNG output in cells from (D), relative to shNC + siControl. (F) Immunoblot of endogenous DHX30 and siRNA-resistant DHX30-HiBiT in cells transfected with siControl or siDHX30 and empty vector (EV) or DHX30. (G) Circular CVB3 WT mNG output in cells from (F), relative to siControl + EV. Data are presented as mean ± SEM. Statistical significance was determined using student’s t test: **, p<0.01; *** p<0.001. Each dot represents one biological replicate.

We focused on DHX30 and NEK7, which acted in both cell types and have not previously been experimentally tested to play a role in circRNA translation. DHX30 is a DExH-box RNA helicase implicated in translational control (Bosco et al., 2021; Rizzotto et al., 2020), and NEK7 is a mitotic kinase required for NLRP3 inflammasome activation (Sun et al., 2020). To test whether their effects depended on the circRNA cargo, we depleted DHX30 and NEK7 and further measured the protein levels of another fluorescent protein (Nano3) and secreted Nanoluciferase (secNluc). Knock down of DHX30 and NEK7 decreased, and increased output from circular CVB3 WT Nano3 (**Figure 3B**) and secNluc (**Figure 3C**) respectively, in both cell lines. The effects were largest with secNluc, where NEK7 knockdown raised output 3.3-fold in HEK293T cells. We also observed that stable shRNA knockdown was able to reproduce these effects. shDHX30 reduced circular CVB3 WT mNG output to 0.41-fold and shNEK7 increased it to 2.64-fold in RD cells (**Figures S5B, C**).

Notably, we observed that the effects of DHX30 and NEK7 knockdown were exerted at the level of protein output rather than on circRNA abundance. To test whether circRNAs were regulated at RNA or protein levels, we transfected circRNA and measured their decay kinetics upon knockdown of DHX30 and NEK7. Knockdown of DHX30 and NEK7 showed comparable circRNA kinetics in shNC, shDHX30 and shNEK7 cells, and was, if anything, modestly more abundant in knockdown cells at 3 and 6 hours post-transfection (**Figure S5E**). Furthermore, the requirement for DHX30 and NEK7 was largely specific to circRNA translation, as we observed limited changes and no change in output from a linear mNG mRNA reporter upon depletion of DHX30 and NEK, respectively (**Figure S5D**).

To place the two factors relative to each other, we depleted DHX30 in control and shNEK7 cells (**Figure 3D**). While knockdown of NEK7 alone increased circRNA protein output by 2.1-fold, knockdown of NEK7 and DHX30 resulted in a reduced output to a similar level of knockdown of DHX30 alone (0.48-fold for siDHX30 and 0.57-fold for shNEK7 and siDHX30; **Figure 3E**). Therefore, DHX30 is required for the increase caused by NEK7 loss. Finally, expressing siRNA-resistant DHX30-HiBiT in DHX30-depleted cells restored circRNA output from 0.69- to 0.92-fold of control (**Figures 3F, G**), confirming that the knockdown phenotype is specific to DHX30.

### DHX30 increases ribosome load on circRNAs across IRES types

As DHX30 loss reduced protein output without lowering circRNA levels, we asked whether DHX30 acts on ribosome recruitment. We transfected the circRNA IRES library into RD control and shDHX30 cells and repeated polysome profiling (**Figure 4A**). DHX30 depletion shifted the library toward lower ribosome load, increasing the fraction of circRNAs in the low-load population (**Figure 4B**). Across individual circRNAs, the heavy/free ratio fell to a median of ∼0.83-fold in shDHX30 cells (*p* < 0.001; **Figure 4C**), suggesting that DHX30 promotes ribosome loading on most IRES-containing circRNAs.

**Figure 4.**
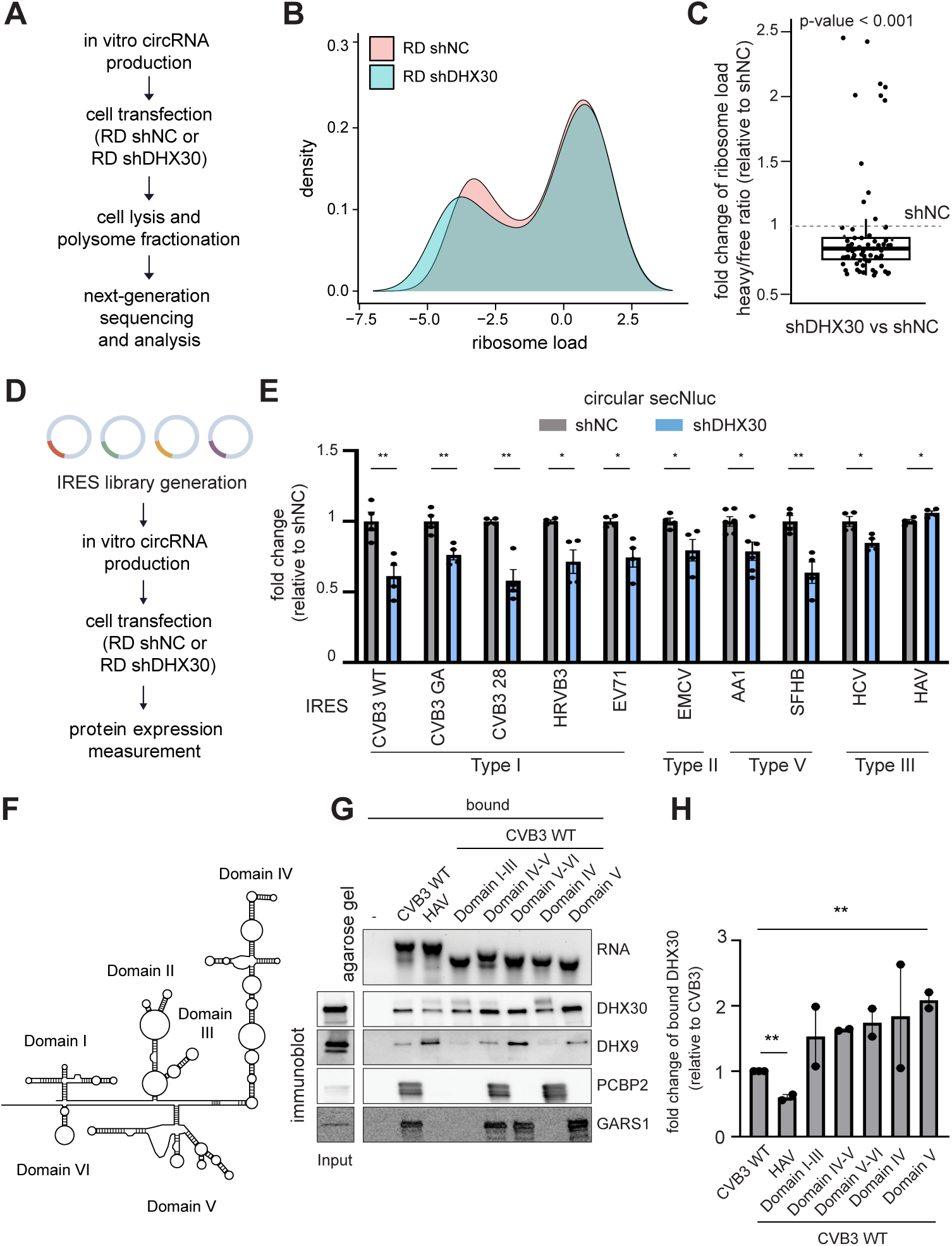
DHX30 promotes ribosome loading across IRES classes and binds multiple CVB3 IRES domains. (A) Workflow for polysome profiling of the IRES library in RD shNC and shDHX30 cells. (B) Distribution of ribosome load in RD shNC and shDHX30 cells. (C) Fold change of heavy/free ratio for each circRNA in shDHX30 versus shNC cells. Dashed line, no change. p < 0.001. P-value was calculated using the Wilcoxon signed-rank test. One dot represents one circular RNA. (D) Workflow for testing a panel of IRES-containing circRNAs. (E) Output of circular secNluc driven by Type I, II, V and III IRESes in RD shNC and shDHX30 cells, relative to shNC for each IRES. (F) Secondary structure of the CVB3 IRES showing domains I–VI. (G) S1 capture of full-length CVB3 IRES, HAV IRES and CVB3 IRES fragments. Top, agarose gel of captured RNA. Bottom, immunoblot of input and bound DHX30, DHX9, PCBP2 and GARS1. (H) Quantification of DHX30 bound in (G), relative to CVB3 WT. In (E) and (H), statistical significance was determined using student’s t test: *, p<0.05; **, p<0.01; *** p<0.001. Each dot represents one biological replicate. Data are presented as mean ± SEM.

We next tested how broadly this dependence extends to IRESes of other structural classes (**Figure 4D**). In RD cells, DHX30 knockdown reduced secNluc output from circRNAs carrying the Type I IRESes CVB3 WT, CVB3 GA, CVB3 28, HRV-B3 and EV71 (0.58–0.76-fold), the Type II EMCV IRES (0.80-fold) and the Type V IRESes AA1 and SFHB (0.79- and 0.64-fold) (**Figure 4E**). Among Type III IRESes, HCV output was mildly reduced (0.85-fold), whereas HAV output was unaffected (1.06-fold). The dependence of CVB3 variants on DHX30 was also observed with Citrin-HiBiT and Nano3 cargos (0.49–0.74-fold; **Figure S6**).

To determine where DHX30 engages the IRES, we captured S1-tagged RNAs comprising the full CVB3 WT IRES, the HAV IRES, or CVB3 sub-fragments spanning domains I–III, IV–V, V–VI, IV or V (**Figure 4F**), and probed bound proteins by immunoblot (**Figure 4G**). We observed that known ITAFs bound as expected, with PCBP2 bound to fragments containing domain IV, GARS1 bound to fragments containing domain V (Andreev et al., 2012; Sean et al., 2009) and DHX9 bound to fragments containing domains V-VI (Dobrikov et al., 2022). In contrast, DHX30 bound to every CVB3 fragment, with the strongest binding to domain V (2.1-fold relative to full-length WT CVB3; **Figure 4H**). DHX30 bound the HAV IRES about 40% less well than the CVB3 WT IRES (**Figure 4H**), consistent with the insensitivity of HAV-driven translation to DHX30 depletion. Together, these results indicate that DHX30 binds Type I IRESes across multiple domains and promotes ribosome loading on circRNAs driven by most IRES classes.

### The DHX30 RNA-binding domain is sufficient to boost circRNA translation

DHX30 contains an N-terminal double-stranded RNA-binding domain (RBD) followed by a helicase core (Lessel et al., 2017). To test which part is required, we expressed a HiBiT-tagged full-length DHX30, DHX30 lacking the RBD (DHX30-ΔRBD), or the RBD alone, in HEK293T cells (**Figure 5A**). Full-length DHX30 increased output from circular CVB3 WT mNG and secNluc by 1.65- and 1.47-fold (**Figure 5B**). DHX30-ΔRBD had little effect (1.14- and 1.06-fold), whereas the RBD alone was as active as the full-length protein (1.53- and 1.47-fold; **Figure 5B**). Thus, RNA binding is required, and the helicase domain is dispensable, for DHX30 to enhance circRNA output.

**Figure 5.**
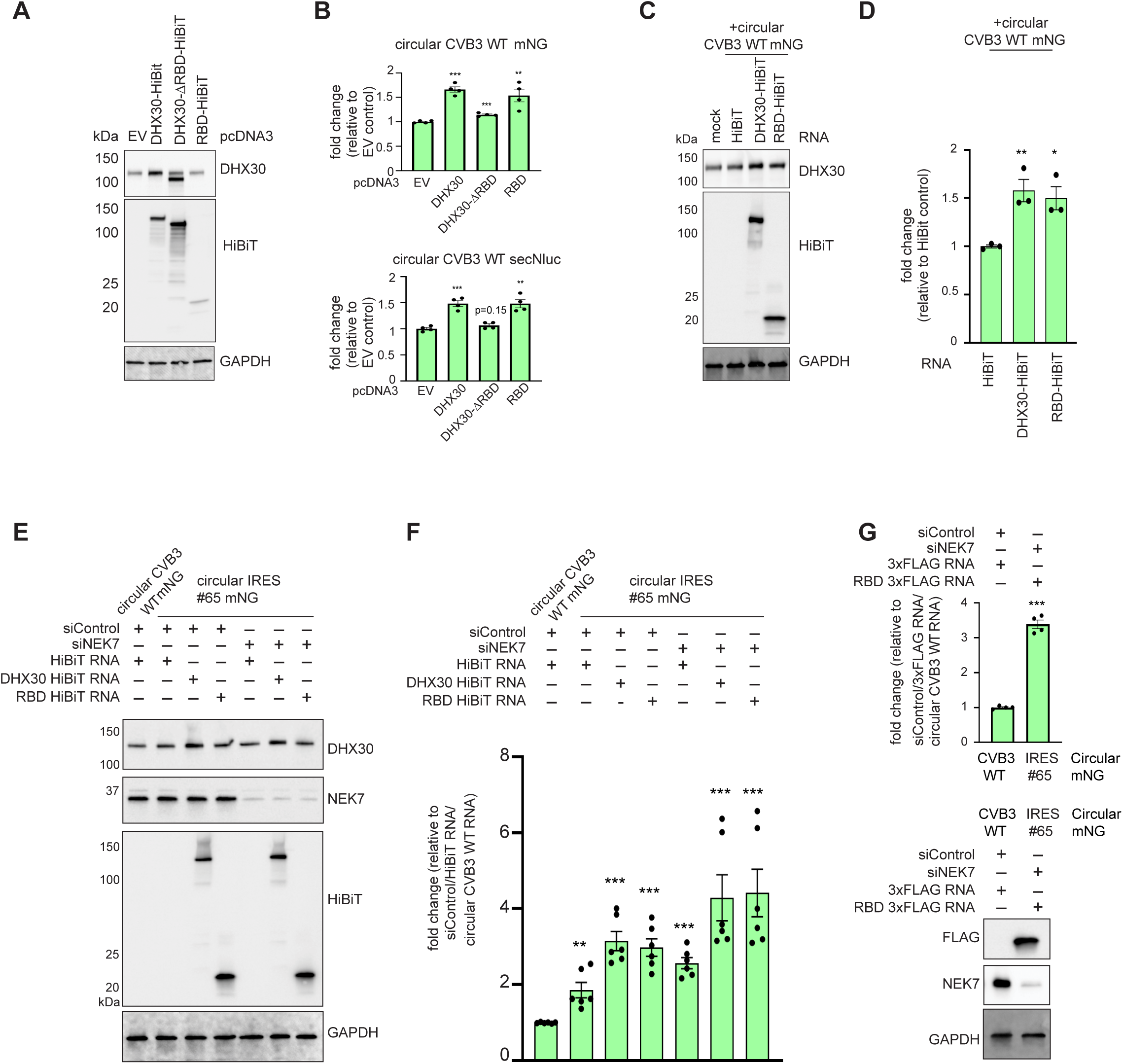
Enhanced circular RNA expression by ectopic expression of DHX30 RBD and NEK7 depletion. (A) Immunoblot of HEK293T cells expressing empty vector (EV), DHX30-HiBiT, DHX30-ΔRBD-HiBiT or RBD-HiBiT. (B) Output of circular CVB3 WT mNG (top) and secNluc (bottom) in cells from (A), relative to EV. (C) Immunoblot of cells co-transfected with circular CVB3 WT mNG and mRNA encoding HiBiT, DHX30-HiBiT or RBD-HiBiT. (D) Circular CVB3 WT mNG output in cells from (C), relative to HiBiT. (E) Immunoblot of HEK293T cells transfected with circular CVB3 WT mNG or circular IRES #65 mNG, siControl or siNEK7, and mRNA encoding HiBiT, DHX30-HiBiT or RBD-HiBiT. (F) mNG output in cells from (E), relative to circular CVB3 WT mNG with siControl and HiBiT mRNA. (G) Top, output of circular Citrin-HiBiT driven by CVB3 WT (siControl + 3xFLAG mRNA) or IRES #65 (siNEK7 + RBD-3xFLAG mRNA) in HEK293T cells. Bottom, immunoblots of FLAG, NEK7 and GAPDH. See Figure S7 for the same experiments in RD cells. Statistical significance was determined using student’s t test: *, p<0.05; **, p<0.01; *** p<0.001. Each dot represents one biological replicate. Data are presented as mean ± SEM.

As therapeutic circRNAs would be co-delivered as RNA, we asked whether DHX30 could be supplied the same way. Co-transfecting circular CVB3 WT mNG with linear mRNA encoding DHX30-HiBiT or RBD-HiBiT produced both proteins (**Figure 5C**) and increased circRNA output 1.58- and 1.50-fold relative to a HiBiT-only control (**Figure 5D**).

Finally, to test the combinatory effects of cis- and trans-acting improvements in HEK293T cells, we combined mNG circRNA carrying the strong IRES #65 with DHX30 expression and NEK7 knockdown (**Figure 5E**). circRNA IRES #65 alone increased output 1.86-fold relative to CVB3 WT (**Figure 5F**). Co-delivering of DHX30-HiBiT or RBD-HiBiT mRNA with circRNA IRES #65 raised output to 3.15- and 2.98-fold, and NEK7 knockdown raised it to 2.57-fold (**Figure 5F**). Combining circRNA IRES #65 with NEK7 knockdown and DHX30 or RBD mRNA gave the highest output, resulting in a 4.29- and 4.42-fold increase in protein levels relative to CVB3 WT (**Figure 5F**). Each component contributed, and their effects combined roughly multiplicatively. With a Citrin-HiBiT cargo, IRES #65 combined with NEK7 knockdown and RBD-3xFLAG mRNA increased output by 3.4-fold (**Figure 5G**). We also observed a similar reproducible pattern in RD cells, whereby IRES #65 alone resulted in an increase of 1.55-fold, and the full combination gave an increase of 2.62-fold in the presence of DHX30 and 2.61-fold in the presence of RBD with mNG as payload (**Figure 5G**). The combination also resulted in a 3.8-fold using Citrin-HiBiT as a payload (**Figure S7**), confirming the generalizability of the combination. As such, pairing an engineered IRES with host-factor modulation substantially increases circRNA protein production across cargos and cell types.

## Discussion

This study links IRES sequence, the circRNA-bound proteome and translational output. Mining natural picornaviruses diversity to generate consensus synthetic sequences yielded IRESes that outperform CVB3 WT by up to 2.4-fold. RNA-centric capture identified hundreds of circRNA-associated proteins whose composition varied with cell type and IRES. Among them, DHX30 and NEK7 emerged as opposing regulators of circRNA translation.

DHX30 is a DExH-box helicase whose mutation causes a neurodevelopmental disorder (Lessel et al., 2017). It regulates translation of specific mRNAs in a motif-dependent (Rizzotto et al., 2020) and localization-dependent (Bosco et al., 2021) manner. We show that DHX30 also promotes translation of IRES-containing circRNAs and raises their ribosome load. We found that the RBD alone was sufficient for this increase and that the helicase core was dispensable. This parallels a recent tethering screen, in which isolated domains of several RBPs, including the DDX21 helicase-ATP domain, reproduced full-length activity on circRNA translation (Lu et al., 2026). Susanto et al. showed that the DHX30 RBD mediates ribosome association (Susanto et al., 2024). We propose that DHX30 binds the IRES through its RBD and bridges it to the ribosome or stabilizes an IRES conformation competent for recruitment. IRESes can struggle to adopt and maintain such conformations (Koch et al., 2020), and our results showing that DHX30 binds across all CVB3 domains, most strongly at domain V, is consistent with a chaperone-like role. Future structural and footprinting studies will be needed to test this model.

Most Type I, II and V IRESes depended on DHX30, but the HAV IRES did not, and DHX30 bound HAV less well. A small subset of library circRNAs even gained ribosome load after DHX30 depletion. DHX30 restricts viral replication through several mechanisms (Chen et al., 2020; Wen et al., 2022; Ye et al., 2010), which might explain repression of some IRESes. Differential DHX30 dependence could be exploited, for example by choosing IRESes matched to the factor repertoire of a target tissue. Recent screens likewise found that ITAF effects depend on IRES identity (Lu et al., 2026; Yu et al., 2026).

NEK7 regulates mitosis and is required for NLRP3 inflammasome activation (Sun et al., 2020). Exogenous circRNAs can trigger innate immune sensing (Chen et al., 2017), so NEK7 depletion might enhance circRNA output by dampening an antiviral response in interferon-competent RD cells. However, NEK7 knockdown also increased output in HEK293T cells, which have weaker innate immune signaling, suggesting that immune-independent mechanisms also likely contribute to its effect. Notably, the NEK7 effect required DHX30, placing DHX30 downstream of or parallel to NEK7 in regulating circRNA output. Whether NEK7 phosphorylates DHX30 or other circRNA-bound proteins is an open question.

Our interactome overlapped little with earlier datasets obtained by ChIRP-MS (Chen et al., 2017) or in situ proximity labeling (Mo et al., 2026), which may be due to differences in capture chemistry, circRNA synthesis, cargo and cell type. Our in vitro capture in lysate favors stable cytoplasmic interactions and may miss transient ones, whereas proximity labeling in the nucleus captures different partners. Proteins recovered across platforms, such as IGF2BP1, IGF2BP3 and LRRK1, should be prioritized for future follow-up studies of circRNA. Indeed, IGF2BP1, was recently shown to be implicated in circRNA export(Yu et al., 2026). Within our own data, detection in a cell line’s pulldown did not predict where a factor was functionally required. GTPBP4 was captured only from HEK293T lysate yet was required only in RD cells, and NEK7, captured only from RD lysate, had a larger effect in HEK293T cells. Detection in pulldowns reflects relative abundance and detection limits rather than absolute presence, and functional dependence is likely shaped by factor levels, redundancy and the broader translational state of each cell type. GTPBP4 is a nucleolar GTPase required for 60S subunit maturation (Lapik et al., 2007), so its effect in RD cells may reflect greater reliance on ribosome biogenesis rather than a direct action on the circRNA.

Protein output varied >100-fold across library IRESes. Correlating binding with output nominated candidate regulators: GARS1, an established poliovirus ITAF (Andreev et al., 2012), correlated positively and was required for full output, whereas SF3B1 correlated negatively. In the weak IRES #7, the GNRA tetraloop is altered at a position shown to be essential in the Type II EMCV IRES (Das and Hussain, 2026; Robertson et al., 1999; Velazquez et al., 2025), suggesting a shared structural requirement. Intramolecular folding also matters: minimizing crosstalk between IRES and cargo improves circRNA output (Xu et al., 2026). Structural models suggest that CVB3 28, from a virulent strain, folds compactly and brings key domains together, whereas CVB3 GA, from an avirulent strain, is more extended (Phillips and Tapprich, 2023). Proximity ligation sequencing (for example SPLASH (Aw et al., 2016)) could test whether CVB3 GA forms more IRES–cargo contacts.

In summary, combining an engineered IRES with DHX30-RBD delivery and NEK7 depletion increased circRNA output 2.6- to 4.4-fold, depending on cell type and cargo. Co-delivering an ITAF as mRNA, or recruiting endogenous factors through engineered binding sites (Lu et al., 2026; Yu et al., 2026), offers practical routes to raise circRNA potency and lower dose, advancing the therapeutic potential of these molecules.

### Limitations of the study

Several limitations of this study should be noted. Because we mapped the circRNA interactome by incubating aptamer-tagged circRNAs in cell lysate rather than capturing them from living cells, our approach may have detected interactions that do not form in the cellular environment while missing transient or compartment-specific ones. In addition, all experiments were performed in HEK293T and RD cells, and it remains to be tested where circRNA output depends on DHX30 and NEK7 in the same way in primary cells, therapeutically relevant tissues or in vivo. Mechanistic questions also remain for both factors. Although our results show that the DHX30 RNA-binding domain is necessary and sufficient to enhance circRNA translation and that DHX30 contacts multiple CVB3 IRES domains, we have not determined whether DHX30 acts by directly bridging the IRES to the ribosome or by remodeling IRES structure to favor initiation. Our data do show, however, that knockdown of DHX30 reduces ribosome load, suggesting it is important for the interaction with the ribosome. How NEK7 restrains circRNA output is less clear still, including whether this effect involves its established role in innate immune signaling. That role also bears on therapeutic application: we used NEK7 knockdown as a proof of concept, and translating this strategy would require a deliverable, transient means of inhibiting NEK7, such as co-delivered siRNA or a small-molecule inhibitor, that does not compromise host defense.

---

**Figure S1. Design of the IRES library (related to Figure 1).** (A) Multiple sequence alignment of representative IRESes ordered by phylogeny, colored by nucleotide and annotated by domain. Black indicates the absence of nucleotides in those domain regions. CVB3 GA and CVB3 28 are marked. (B) Pipeline for generating 16 consensus IRESes from clusters with >50 sequences. (C) EX gel of circular IRES Citrin-HiBiT library RNA from in vitro transcription to final purified product.

**Figure S2. Correlation of selected library IRESes between ribosome load and protein output (related to Figure 1).** Correlation between ribosome load (heavy/free ratio) and protein output for IRESes. Pearson R = 0.7.

**Figure S3. circRNA interactome in HEK293T and RD lysates (related to Figure 2).** (A) Agarose gel of circular CVB3 WT mNG with or without the S1 motif before (IVT) and after capture (Bound). (B) Silver stain of proteins captured from HEK293T and RD lysates. (C) Reproducibility of protein abundance between replicates. (D) Heatmaps of capture enrichment (left) and mRNA abundance (TPM, right) for shared, RD-specific and HEK293T-specific binders. Selected proteins are labeled. (E) Overlap with circRNA interactomes from Chen et al. (2017) and Mo et al. (2026). (F) Tissue specificity (weighted tau; HPM and DepMap) of circRNA-associated proteins. DHX30 and NEK7 are highlighted.

**Figure S4. IRES-specific circRNA interactomes (related to Figure 2).** (A) Agarose gels of circular mNG RNAs with the indicated IRESes before (IVT) and after capture (Bound). (B) Silver stain of captured proteins. (C) Reproducibility of protein abundance between replicates for each IRES.

**Figure S5. Validation of knockdowns and circRNA stability (related to Figure 3).** (A) Immunoblots of siRNA knockdowns in HEK293T and RD cells. (B) Immunoblot of stable shNC, shDHX30 and shNEK7 RD cells. (C and D) Output of circular CVB3 WT mNG (C) and linear mNG (D) in cells from (B), relative to shNC. (E) circRNA levels after transfection in shNC, shDHX30 and shNEK7 cells, relative to 0 h. Left, time course; right, individual time points. Statistical significance was determined using student’s t test: *, p<0.05; **, p<0.01; *** p<0.001. Each dot represents one biological replicate. Data are presented as mean ± SEM. Mean values are indicated in panel (E).

**Figure S6. DHX30 dependence of CVB3 IRES variants with other cargos (related to Figure 4).** Output of circular Citrin-HiBiT (left) and Nano3 (right) driven by CVB3 WT, CVB3 GA or CVB3 28 in shNC and shDHX30 cells, relative to shNC. Statistical significance was determined using student’s t test: **, p<0.01; *** p<0.001. Each dot represents one biological replicate. Data are presented as mean ± SEM. Mean values are indicated.

**Figure S7. IRES engineering combined with host-factor tuning in RD cells (related to Figure 5).** (A) Immunoblot of RD cells transfected with circular CVB3 WT mNG or circular IRES #65 mNG, siControl or siNEK7, and mRNA encoding HiBiT, DHX30-HiBiT or RBD-HiBiT. (B) mNG output in cells from (A), relative to circular CVB3 WT mNG with siControl and HiBiT mRNA. (C) Output of circular Citrin-HiBiT driven by CVB3 WT (siControl + 3xFLAG mRNA) or IRES #65 (siNEK7 + RBD-3xFLAG mRNA) in RD cells. Right, immunoblots of FLAG, NEK7 and GAPDH. Data are presented as mean ± SEM. Statistical significance was determined using student’s t test: *** p<0.001. Each dot represents one biological replicate.

## Method details

### Cell Culture

Rhabdomyosarcoma (RD) cells and HEK293T cells (ATCC) were cultured in DMEM media (Cat: 10569010, Life Technologies) with addition of 10% fetal bovine serum and 1X penicillin-streptomycin. Cells were maintained at 37 °C in a humidified incubator with 5% CO₂.

### Analysis of IRES sequences

A total of 6,337 complete genome sequences from the family Picornaviridae, together with their associated annotations, were retrieved from the NCBI Virus database. IRES sequences were extracted from each genome based on the 5′ UTR or CDS feature annotations and aligned using MUSCLE v5.3 with the Super5 algorithm. A maximum-likelihood phylogenetic tree was inferred from the alignment using IQ-TREE v3.0.1 under the Jukes-Cantor (JC) substitution model (-m JC). Sequences were then clustered based on the resulting tree using TreeCluster.py v1.0.4 with a distance threshold of 0.7 (-t 0.7).

### Consensus sequence generation

Only clusters containing more than 50 sequences were used for consensus sequence determination. Within each cluster, alignment columns with less than 75% occupancy (i.e., gaps in more than 25% of sequences) were excluded. At each remaining position, the most frequent nucleotide was assigned to the consensus sequence.

### Generation of stable cell lines

0.5µg of shNC, shNEK7 and shDHX30 plasmids containing Blasticidin (Blast) resistant gene were transfected into 2×10^5 RD cells via nucleofection (V4XC-2032 Amaxa 4D-Nucleofector kit, Lonza) according to manufacturer’s protocol. Nucleofected cells were seeded into 12-well cell culture plates for cell attachment overnight after which 10µg/ml blasticidin (ThermoFisher Sci, stock 10mg/ml) was added into fresh media for selection. Mock control without any plasmids was also treated with 10µg/ml blasticidin. This group of cells died after 5 – 6 days in culture, while those transfected cells survived gradually as part of selection process. Stable cells are maintained in 10µg/ml blasticidin selection media to be expanded and frozen down for storage purposes. Expanded cells are routinely validated having successful knockdown of NEK7 and DHX30 via protein gel electrophoresis (SDS-PAGE).

### Nucleofection of targeted RNA(s) into cells and processing of lysates for polysome profiling

Five million cells were transfected with the RNA(s) using a V4XC-2024 Amaxa 4D-Nucleofector kit, (Lonza), according to manufacturer’s protocol. After nucleofection, cells were seeded into 10cm cell culture dish and incubated at 37 °C in a humidified incubator with 5% CO₂ for 6 hrs, allowing the cells to attach. After 6 hrs, transfection media was removed and fresh media containing 100µg/ml cycloheximide (CHX) (Sigma, stock 100mg/ml) was added. Cells were placed back to the CO2 incubator for 10mins after which media was removed, and cells were washed with PBS containing 100µg/ml CHX. Then, 0.25% trypsin containing 100µg/ml CHX was used to dissociate cells and complete media containing 100µg/ml CHX was added to neutralize the trypsin, and cells were collected in 15ml centrifuge tube. The cells were pelleted at 200xg for 3mins at 4oC and transferred to new 1.5ml tube using ice-cold PBS+ 100µg/ml CHX. Cells were pelleted again and 500µl freshly prepared lysis buffer (0.014M Tris pH7, 0.006M Tris pH8, 0.15M NaCl, 0.015M MgCl2, 8% Glycerol, 1% Triton X-100, 0.5% deoxycholate, 0.001M DTT, 0.2mg/ml CHX, 1X protease inhibitor, 0.02U/ul Turbo DNase, 0.2U/ul SUPERase-In RNase Inhibitor) was used to lyse the cell pellets, vortex for 30sec and place on ice for 30sec for three times. Subsequently. lysates were centrifuged at 800xg at 4°C for 5mins and supernatant was transferred to new tube. This step removed nuclei and large membrane fragments and was repeated twice. Next, supernatant was spun at 8000xg at 4°C for 5mins to remove microsomes and ER membrane fragments. Supernatant was collected again and spun at max speed at 4°C for 5mins to remove mitochondria. Final supernatant was used for polysome fractionation experiment.

### Polysome Profiling using Sucrose Gradient Fractionation

Linear sucrose gradients (20-50% (w/v) sucrose, 20 mM Tris-HCl pH 7.5, 15 mM MgCl2, 150 mM NaCl, 1 mM dithiothreitol, 100 μg/mL cycloheximide, in nuclease-free water were made in 13.2 mL open-top thinwall 14×89 mm centrifuge tubes (Beckman Coulter, 344059) using a gradient maker (Biocomp, 107). Before layering the samples onto the gradient, 300 µL of sucrose gradient solution was removed from each centrifuge tube. Then, 300 µL of cytoplasmic lysate was loaded onto each tube carefully with P200 micropipette. The samples were centrifuged using a SW 41 Ti swinging bucket rotor (Beckman Coulter, 331362) at 40,000 rpm for 2.5 hrs at 4 °C in Optima XPN ultracentrifuge. For each sample, fractions were collected using the piston gradient fractionator (Biocomp, 152) with a piston speed of 0.20 mm/sec and 10 data points of continuous A260 measurement per mm. For each sample, 16 fractions, with ∼700 µL per fraction, were collected. Data recording was initiated at the slow start point, and dead volume was recovered and combined with the last fraction.

### Processing of polysome fractions for deep sequencing

RNA is extracted from 4 polysome fractions (free, light, medium and heavy) and is treated with DNase to remove any genomic DNA. After column clean up, equal volume of RNA is reverse transcribed with random hexamer using SuperScript IV reverse transcriptase (Thermo Fischer Scientific) according to manufacturer’s protocol. Resultant cDNA is used as template for amplification using IRES F and R primers with 14 cycles and PCR products are purified using AMPure XP beads (0.7X). Purified PCR products from different polysome fractions are barcoded using Native Barcoding Kit 24 V14 (SQK-NBD114.24, Oxford Nanopore Technologies) and they loaded into PromethION DNA Flow Cells (FLO-PRO114M) for sequencing.

### Read mapping and ribosome load analysis

Sequencing reads were mapped to the reference sequences using minimap2 with the Oxford Nanopore preset (-ax map-ont). Alignments were retained only if they spanned at least 80% of the reference sequence length and ended at least 20 nt from 3’ end of the reference. Differential abundance between polysome fractions was assessed with DESeq2, and ribosome load was calculated as the log2 fold change between heavy fractions and free fractions for the Citrin HiBiT constructs.

### siRNA transfection

Reverse transfection of siRNA was performed using Lipofectamine RNAiMAX Reagent (ThermoFisher Scientific) according to the manufacturer’s protocol. Cells were passaged at 80 – 90% confluency on the day of transfection and counted to determine cell numbers before start of transfection. 4-40pmol of siRNA was used for each sample in accordance with this ratio (25pmol siRNA: 7.5µl of RNAiMAX reagent). The diluted RNAiMAX reagent was added to Opti-MEM media (ThermoFisher Scientific). In a separate tube, siRNA was diluted with Opti-MEM and then transferred to the diluted RNAiMAX reagent in a 1:1 ratio. The content was incubated at room temperature for 5mins before transferring to a 6-well cell culture plate. 1.5 × 10^6 cells were then added with fresh media to the siRNA complexes. Cells were maintained at 37 °C in a humidified incubator with 5% CO₂ for at least 24hrs.

### RNA transfection

RNA transfection was performed using Lipofectamine MessengerMAX Reagent (ThermoFisher Scientific) according to manufacturer’s protocol. Cells were plated to reach 60 – 80% confluency at the time of transfection. In each experimental set-up, equal mole of RNA(s) was transfected in accordance with this ratio (1µg RNA: 3µl of lipofectamine reagent). Lipofectamine MessengerMAX was diluted with Opti-MEM, mix briefly and incubated at room temperature for 10mins. In a separate tube, RNA was diluted with Opti-MEM. The diluted RNA was added to the diluted lipofectamine MessengerMAX (1:1 ratio) and incubated at room temperature for another 5mins. Finally, the RNA-lipid complex was added to the cells. Cells were maintained at 37 °C in a humidified incubator with 5% CO₂ for 1 – 3 days.

### Fluorescence Measurement of intracellular mNG and Nano3 protein

On the day of harvesting, spent media was removed, cells were washed once with ice-cold PBS. For a 12-well plate: cells were lyzed using 100 – 120µl cell lysis buffer (25mM Tris HCL pH7, 150mM NaCL, 1% NP-40 + 1X protease inhibitor) for a 12-well plate and rocked gently on a shaker for 10 mins. Cell lysates were then transferred to new tubes and pipette a few times to mix. Tubes were vortex briefly for 10 sec and kept on ice for 10 sec. This step was repeated thrice. Next, cell lysates were spun at max speed for 10 mins at 4°C and supernatant was collected into new tubes. 50µl of the supernatant was loaded to a black flat-bottom 96-well micro plate (Greiner) and read using Tecan microplate reader. mNG fluorescence was measured at excitation wavelength of 485nm and emission wavelength of 535nm; Nano3 fluorescence was measured at excitation wavelength of 645nm and emission wavelength of 690nm.

### Luminescence Measurement of intracellular HIBIT protein or secreted NanoLuc luciferase

On the day of harvesting, cells were lysed and pelleted by centrifuge at maximal speed at 4°C. Clear lysates were added to 50µl of the substrate/s in buffer provided, prepared according to manufacturer’s protocol (Nano-Glo HiBiT Extracellular Detection kit, Promega) and loaded into a white flat-bottom 96-well microplate (Grenier). After a 3 – 5 min wait, the plate was read via luminescence mode using Tecan microplate reader. For measuring luminescence of secreted NanoLuc (secNluc), 10µl of media was added to 50µl of the substrate/s in buffer provided, prepared according to manufacturer’s protocol (Nano-Glo Luciferase assay kit, Promega) and loaded into a white flat-bottom 96-well microplate (Grenier). After a 3 – 5 min wait, the plate was read via luminescence mode using Tecan microplate reader.

### Circular RNA pull-down assays

One hundred microliters of Streptavidin C1 beads (ThermoFisher Scientific) were added to 1.5ml tubes and washed three times with 1ml 1X FG buffer (50mM Tris pH7, 10mM MgCl2). Beads were gently pelleted at 500rpm for 1min at 4°C. DynaMagnetic rack (ThermoFisher Scientific) was used to pull down the C1 beads between each wash. 500µl Nucleic Acid Detection Blocking Buffer (ThermoFisher Scientific) was then added to the C1 beads, rotating at room temperature for 15 mins. After blocking, C1 beads were washed with 1ml 1X FG buffer twice.

Thirty micrograms of RNA was circularized using 100µl 1X FG containing 1mM DTT, 2mM GTP, 1µl SUPERase-In RNase Inhibitor at 55°C for 15 mins at 300rpm shaking. After circularization, the tubes were placed on ice for 5mins. This 100µl circularized RNA was added to the prewashed C1 beads and incubated at room temperature for 1hr under rotation to permit binding of circularized RNA to C1 Streptavidin beads. Next, RNA bounded beads were washed four times with 1ml wash buffer (20mM Tris pH7, 300mM NaCL, 15mM MgCl2, 0.02% Tween20). Beads were pelleted at 500rpm for 1min at 4°C and magnetic rack was used to pull down the beads to allow removal of buffer between each wash. After the final wash, 35mg total proteins from lysates of either HEK293T or RD cells was used per binding reaction. Lysates were prepared using 2X lysis buffer containing 100mM Tris pH7, 300mM NaCl, 20mM MgCl2, 4mM DTT, 2% NP40 (1 ratio volume of lysis buffer: 1 ratio volume of cell pellet), with 1X protease inhibitor and SUPERase-In RNase Inhibitor. The incubation of immobilized RNA and lysates was done at 4°C for 2 hr under rotation. Subsequently, beads were washed six times using 1ml wash buffer, with centrifugation and putting on magnetic rack between each wash. Elution was carried out using 5µg RNase A (Ambion) in 50µl low salt buffer (20mM Tris pH7, 30mM NaCL, 5mM MgCl2, 2mM DTT) with 1X protease inhibitor at room temperature for 10 mins under rotation. Eluates were submitted for mass spectrometry analysis and were used to run silver stain gel. Silver staining was performed on a polyacrylamide gel and staining procedures was carried out according to manufacturer’s protocol (Silver Quest, ThermoFisher Scientific).

### Mass spectrometry and analysis

Protein eluates were digested with trypsin (Promega) using S-Trap Micro Spin Columns (ProtiFi) according to the manufacturer’s protocol. Peptides were analyzed using a nanoACQUITY UPLC system (Waters) coupled to an Orbitrap Eclipse mass spectrometer (Thermo Fisher Scientific). Peptides were trapped on an M-Class Symmetry C18 trap column (Waters; 180 µm × 20 mm, 5 µm, 100 Å) and separated on a BEH C18 analytical column (Waters, 75 µm × 200 mm, 1.7 µm, 130 Å) using an acetonitrile gradient of 5% for 2 min, 5-35% over 33 min and 35-60% over 5 min in 0.1% formic acid at 300 nL/min. Data were acquired in top 20 data-dependent acquisition mode, with Orbitrap MS1 scans over m/z 350-1,600 acquired at a resolution of 120,000, followed by CID fragmentation at 35% normalized collision energy, and MS2 detection in the linear ion trap.

Protein abundance data were analyzed in R using the DEP package (Zhang et al., 2018). Missing values were handled using a two-step imputation strategy. Proteins undetected in all replicates of a given condition were assigned a small value corresponding to the lower limit of detection, whereas proteins with partial missingness within a condition were imputed using a k-nearest neighbours (KNN) algorithm. Differential protein abundance was determined using protein-wise linear models with empirical Bayes moderation, and P values were adjusted using the Benjamini-Hochberg method. Proteins with an adjusted P value < 0.05 and |log2 fold change| > 1 were considered significantly differentially expressed. The Gene Ontology (GO) enrichment analysis was performed using the clusterProfiler package (Yu et al., 2012).

Protein expression specificity was evaluated using publicly available datasets from the Human Proteome Map (HPM) and the cancer dependent map project (DepMap). HPM expression values were log2-transformed. DepMap protein abundance measurements were aggregated by averaging across entries corresponding to the same gene. For each gene, the tissue specificity was quantified using a modified expression-weighted Tau (τ_ω) metric, defined as the conventional τ score multiplied by an abundance-dependent weighting factor, x_max/(x_max+k), where x_max represents the maximal observed expression and k corresponds to the 5th percentile of the gene-wise maximum expression distribution. This weighting reduces inflation of specificity scores caused by low-abundance proteins.

### Production of circular and linear RNA

DNA fragments of IRES and genes are synthesized and cloned into constructs that have T7 promoter for in vitro transcription. Sequences of these constructs are confirmed by Sanger sequencing and they are provided in the supplementary section. To make circular RNA, about 300ng linearized plasmids were used as template per IVT reaction for RNA synthesis using HiScribe T7 High Yield RNA synthesis kit (NEB) according to the manufacturer’s instructions. Reactions were incubated at 37°C for 2 h and IVT templates were subsequently degraded with 2µL DNase I (Thermo Fisher) per IVT reaction for 20 minutes at 37°C. The remaining RNA was then column purified. Subsequently, purified RNA was incubated for 15 minutes with the addition of a final concentration of 2mM GTP for circularization at 55°C in buffers containing 15mM MgCl2, 50mM Tris-HCl pH 7.0 and 1mM DTT. To enrich circular RNA, circularized RNA samples, after column purification, were poly A tailed using poly A polymerase (NEB) following manufacturer’s protocol. Subsequently, these samples were column purified and treated with home-made recombinant RNase R at 37°C for 30 minutes, followed by column clean up. Lastly, these RNA samples were further purified by cellulose to remove double-stranded RNA contaminants and then treated with quick CIP (NEB). For linear mRNA, it is synthesized using the HiScribe T7 High Yield RNA Synthesis Kit (NEB) with the following modifications: CleanCap AG (3’ OMe) (Trilink-7413) was added to a final concentration of 4mM and m1Ψ (Trilink-1081) was fully substituted for UTP. Subsequently, these IVT products are purified by Monarch columns (NEB). RNA quality is checked by agarose gel or 2% E-Gel EX Agarose gels with SYBR-GOLD II (Thermo Fisher).

### RNA isolation and real time quantitative PCR (RT-qPCR)

Transfected cells were harvested using Trizol reagents at various time points and RNA was isolated according to the manufacturer’s instructions, followed by DNase I treatment to remove genomic DNA. Reverse transcription was performed using the iScript cDNA synthesis kit (Bio-Rad), and RT-qPCR was performed using SsoAdvanced Universal SYBR Green Supermix reagent (Bio-Rad). RT-qPCR cycling conditions are: 98°C for 1 minutes, [98°C 10 seconds, 60°C 25 seconds] (40 cycles). Relative RNA levels of mNG were normalized to SDHA and are expressed relative to the control in each experiment. Primer sequences are listed in the supplementary materials.

### Library preparation for RNA-seq and analysis

Total RNA is isolated from 293T and RD cells using Trizol reagent and mRNA is enriched using Poly(A)Purist™ MAG Kit (Thermo Fisher Scientific) according to manufacturer’s instructions. Subsequently, about 200ng polyA enriched RNA is used for library preparation with NEBNext Ultra II RNA kit for Illulmina paired end 150bp sequencing. RNA abundance of 293T and RD were analysed using a standard RNA-seq pipeline. Sequencing data underwent deduplication and quality control by fastp. Mapping was performed by STAR (Spliced Transcripts Alignment to a Reference), using the GRCh38 primary assembly genome and the GENCODE v48 primary assembly gene annotations as reference. STAR alignment results were compiled by featureCounts for data analysis in R. Raw read counts were converted to transcripts per million (TPM) by normalising the counts to their respective feature lengths in kilobases, followed by scaling the length-normalised counts such that the sum of values for each sample was one million.

## Acknowledgements

We thank colleagues from Dr. Wan Yue’s group for discussion. We also thank Dr. Song Haiwei and his team at Institute of Molecular and Cellular Biology for providing reagents for experiments. This work is supported by the HHP IAF-PP Programme (H22J1a0050), Singapore.

