## Supplementary figures and images for "Mapping the circular RNA interactome reveals host factors that set IRES-dependent protein output"

### Supplementary figures

#### Figure S1

**A**

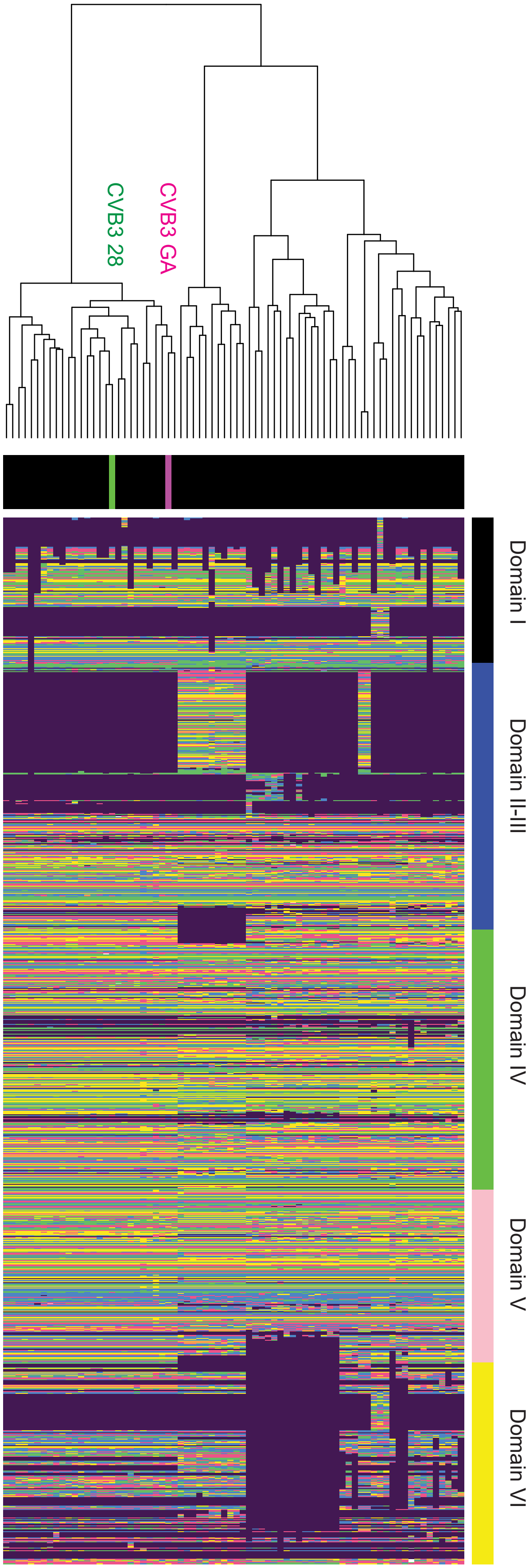


**B**

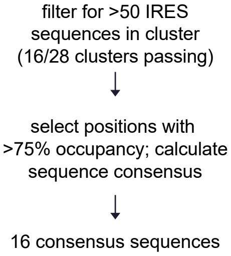


**C**

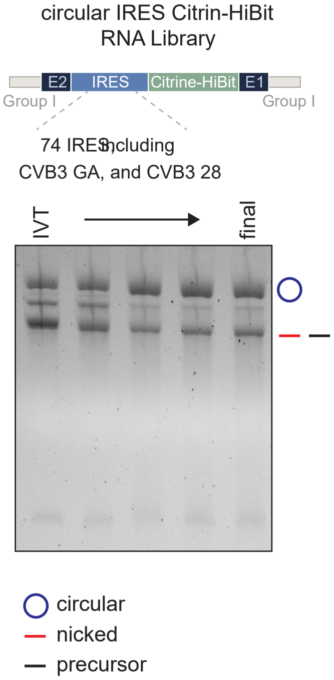

#### Figure S2

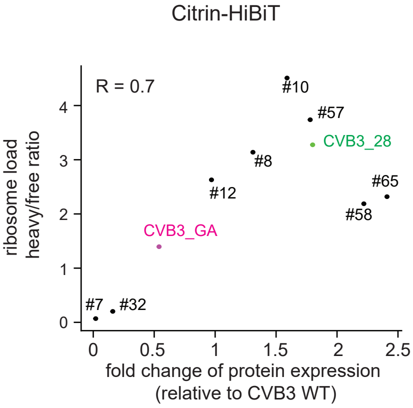

Citrin-HiBiT
R = 0.7
#10
#57
CVB3_28
#8
#12
#65
#58
CVB3_GA
#7
#32
ribosome load
heavy/free ratio
4
3
2
1
0
0 0.5 1 1.5 2 2.5
fold change of protein expression
(relative to CVB3 WT)

#### Figure S3

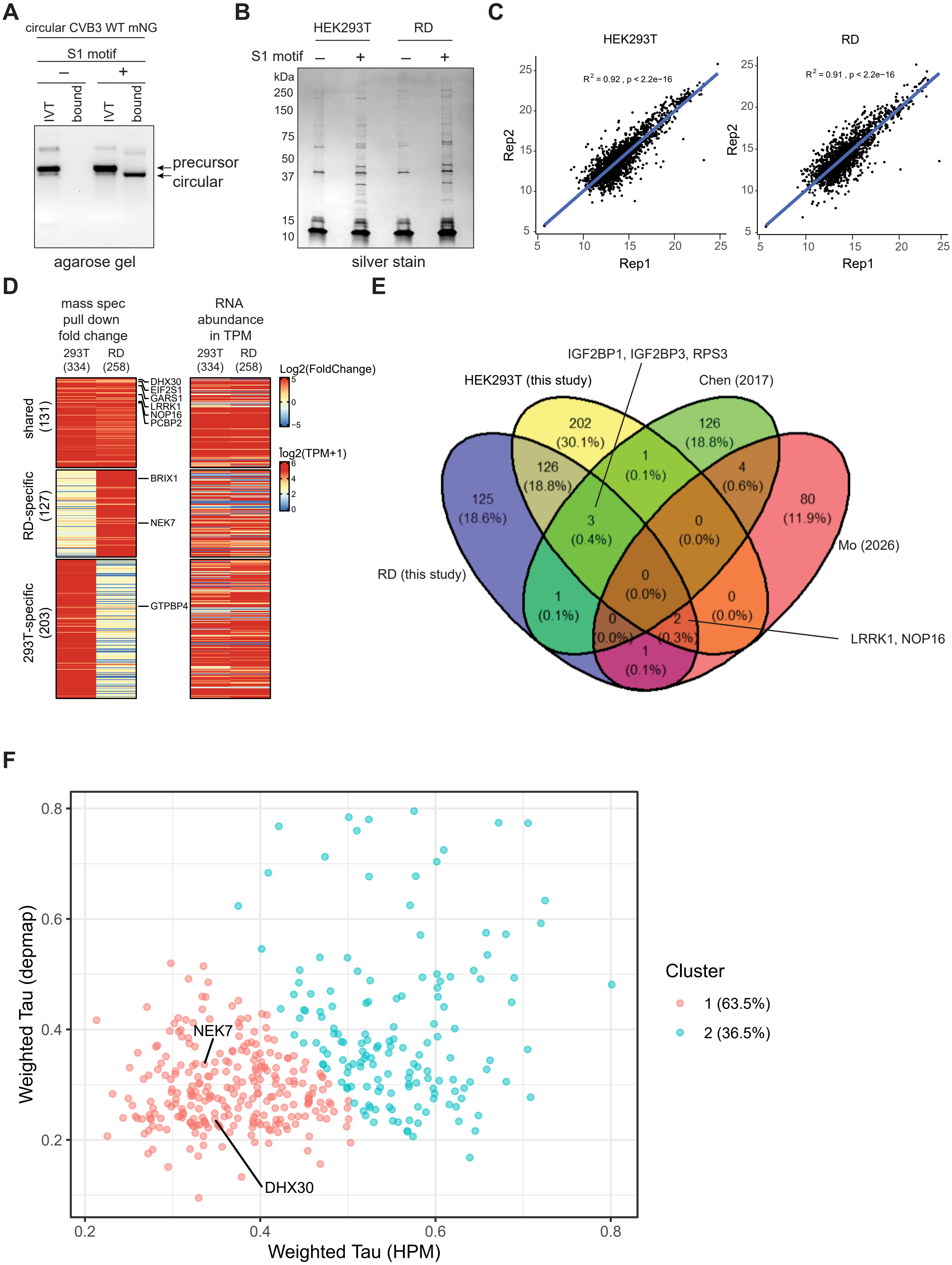


A
circular CVB3 WT mNG
S1 motif
– +
IVT
bound
IVT
bound
precursor
circular
agarose gel

B
HEK293T
RD
S1 motif – + – +
kDa
250
150
75
50
37
15
10
silver stain

C
HEK293T
$R^2 = 0.92$ , $p < 2.2e-16$
Rep2
25
20
15
10
5
5 10 15 20 25
Rep1
RD
$R^2 = 0.91$ , $p < 2.2e-16$
Rep2
25
20
15
10
5
5 10 15 20 25
Rep1

D
mass spec pull down fold change
293T (334)
RD (258)
RNA abundance in TPM
293T (334)
RD (258)
shared (131)
RD-specific (127)
293T-specific (203)
DHX30
EIF2S1
GARS1
LRRK1
NOP16
PCBP2
BRIX1
NEK7
GTPBP4
Log2(FoldChange)
5
0
−5
log2(TPM+1)
6
4
2
0

E
IGF2BP1, IGF2BP3, RPS3
HEK293T (this study)
Chen (2017)
RD (this study)
Mo (2026)
LRRK1, NOP16
202 (30.1%)
126 (18.8%)
126 (18.8%)
1 (0.1%)
4 (0.6%)
125 (18.6%)
80 (11.9%)
3 (0.4%)
0 (0.0%)
0 (0.0%)
1 (0.1%)
0 (0.0%)
0 (0.0%)
2 (0.3%)
1 (0.1%)

F
Weighted Tau (depmap)
0.8
0.6
0.4
0.2
0.2 0.4 0.6 0.8
Weighted Tau (HPM)
NEK7
DHX30
Cluster
1 (63.5%)
2 (36.5%)

#### Figure S4

**A**

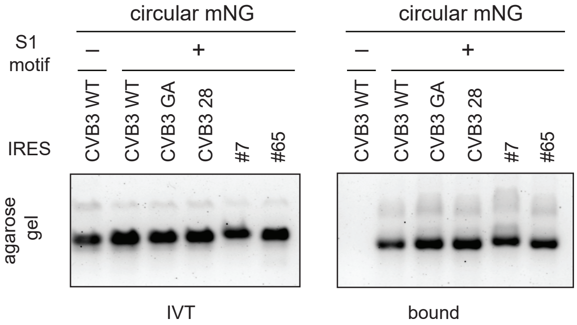


**B**

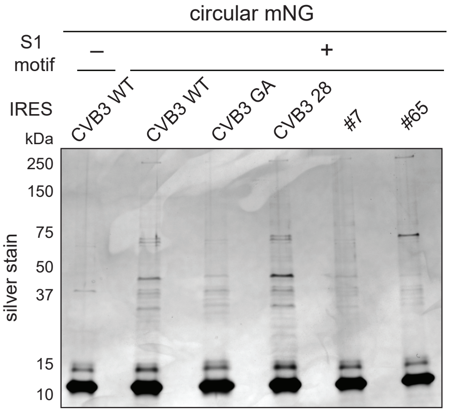


**C**

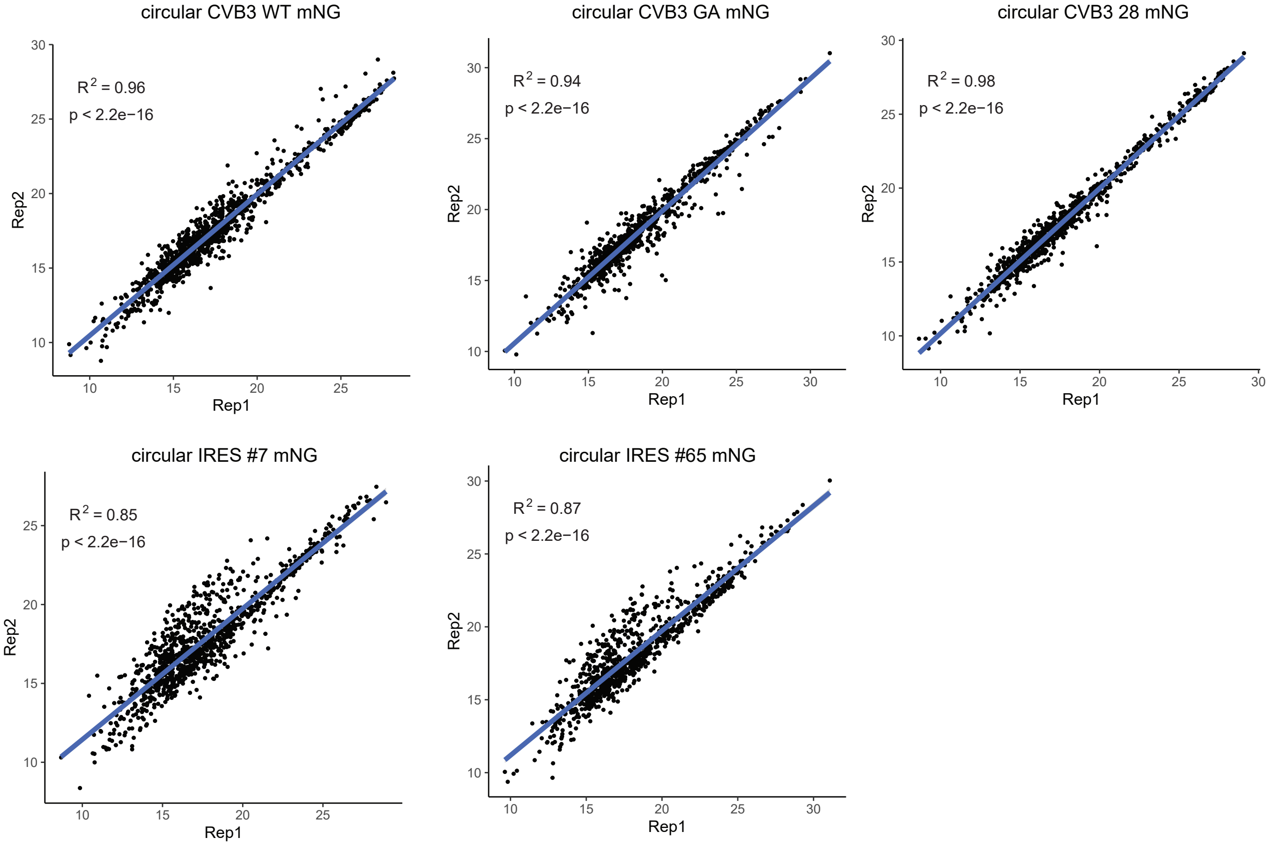

#### Figure S5

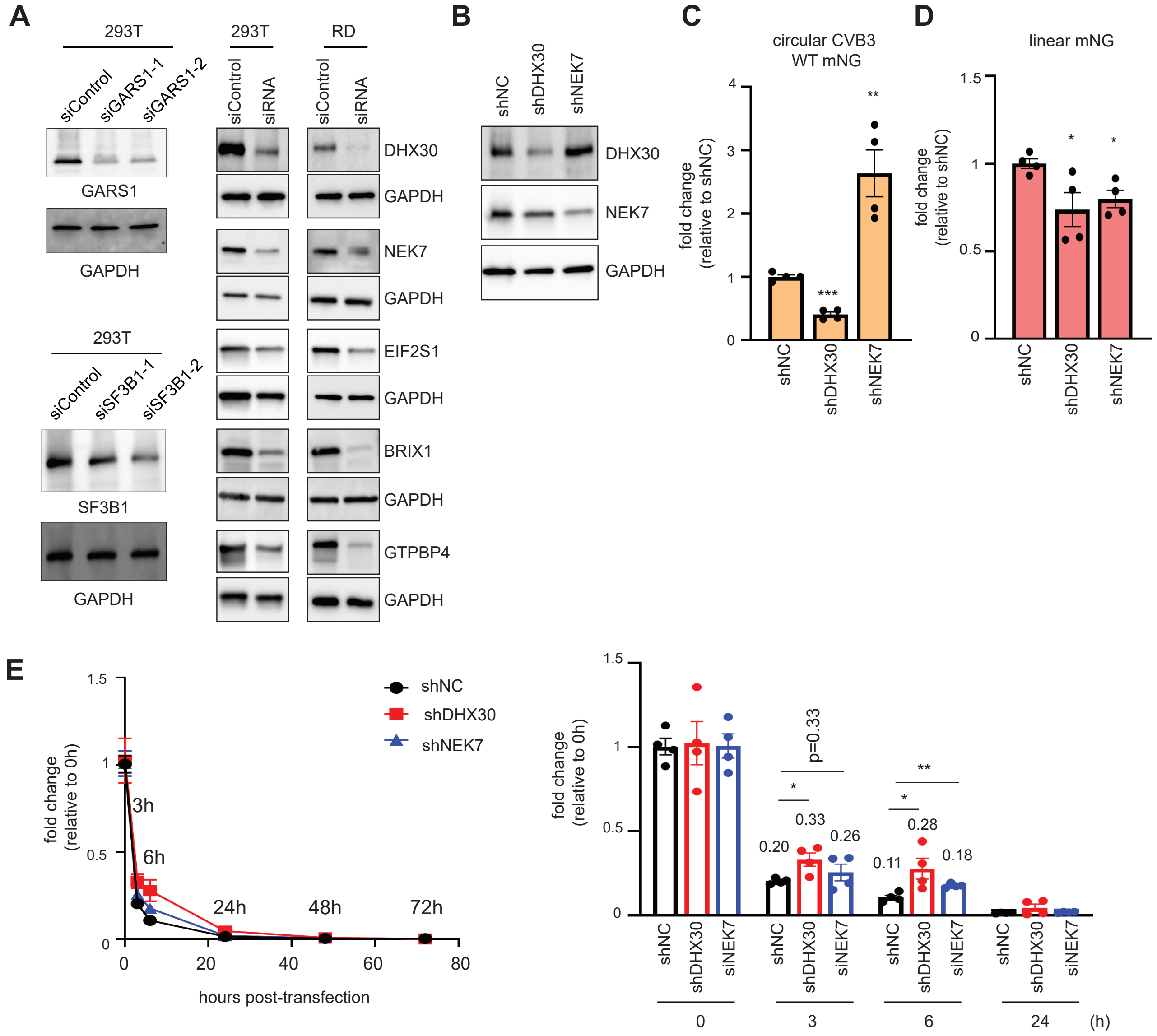


A
293T
siControl
siGARS1-1
siGARS1-2
GARS1
GAPDH
293T
siControl
siSF3B1-1
siSF3B1-2
SF3B1
GAPDH
293T
siControl
siRNA
RD
siControl
siRNA
DHX30
GAPDH
NEK7
GAPDH
EIF2S1
GAPDH
BRIX1
GAPDH
GTPBP4
GAPDH
B
shNC
shDHX30
shNEK7
DHX30
NEK7
GAPDH
C
circular CVB3 WT mNG
fold change (relative to shNC)
4
3
2
1
0
***
**
shNC
shDHX30
shNEK7
D
linear mNG
fold change (relative to shNC)
1.5
1
0.5
0
*
*
shNC
shDHX30
shNEK7
E
fold change (relative to 0h)
1.5
1
0.5
0
3h
6h
24h
48h
72h
0
20
40
60
80
hours post-transfection
shNC
shDHX30
shNEK7
fold change (relative to 0h)
1.5
1
0.5
0
0.20
0.33
0.26
*
p=0.33
0.11
0.28
0.18
*
**
shNC
shDHX30
siNEK7
0
shNC
shDHX30
siNEK7
3
shNC
shDHX30
siNEK7
6
shNC
shDHX30
siNEK7
24
(h)

#### Figure S6

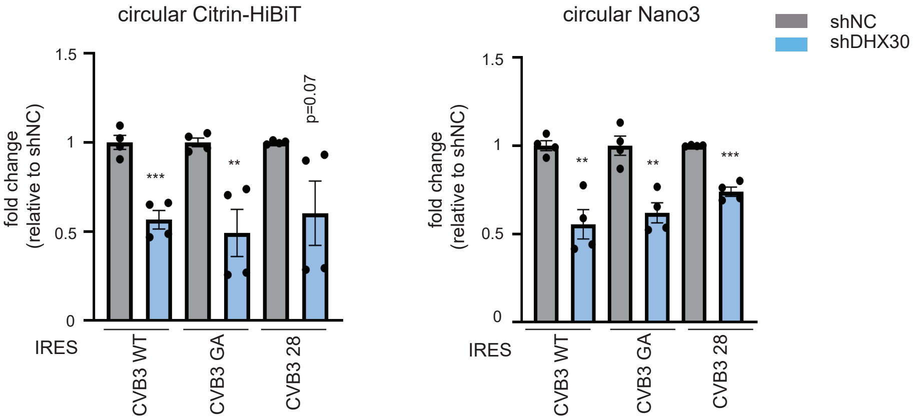

circular Citrin-HiBiT
fold change (relative to shNC)
1.5
1
0.5
0
***
**
p=0.07
IRES
CVB3 WT
CVB3 GA
CVB3 28
circular Nano3
fold change (relative to shNC)
1.5
1
0.5
0
**
**
***
IRES
CVB3 WT
CVB3 GA
CVB3 28
shNC
shDHX30

#### Figure S7

**A**

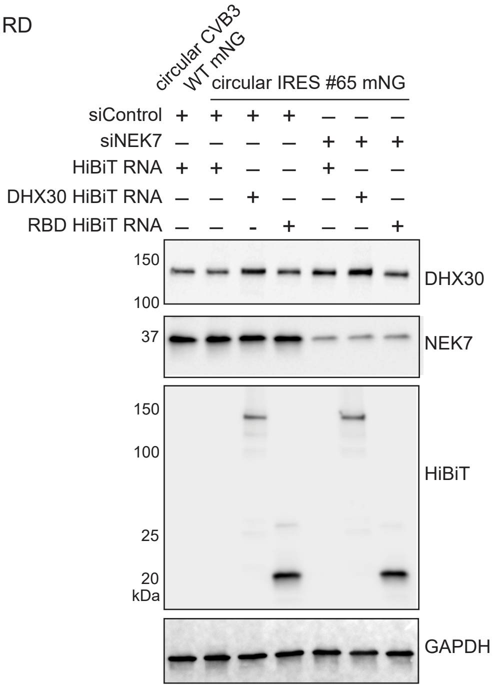



**B**

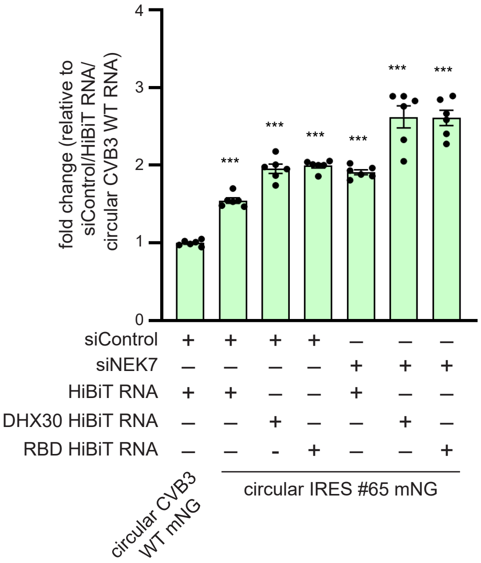



**C**

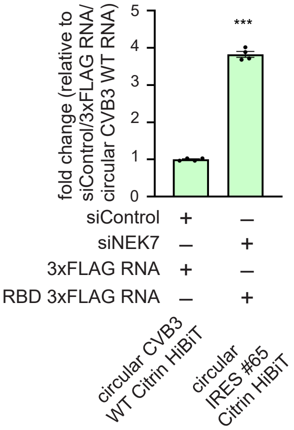



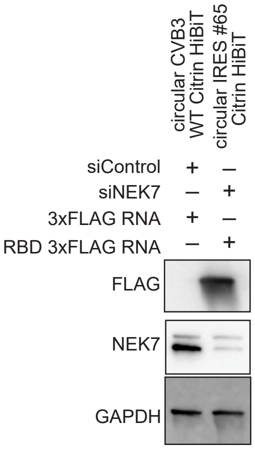
